# Native Iliopsoas–Bone Contact and Excursion Across Hip Postures and Anatomical Variation: A CT-Based Finite Element Study of 200 Hips

**DOI:** 10.64898/2026.12.08.772335

**Authors:** Xuzheng Han, Huizhou Yang, Tim N. Board, Casey A. Myers, Paul J. Rullkoetter, Chadd W. Clary

## Abstract

Internal snapping hip syndrome and iliopsoas impingement are common hip pathologies, yet the mechanics of iliopsoas contact with the pelvis and femur have not been characterized at a population scale. We developed a CT-based, patient-specific finite element workflow to quantify peri-acetabular iliopsoas–bone interaction in 200 hips reconstructed from CT scans. For each hip, a deformable iliopsoas musculotendinous volume with spatially varying material properties wrapped over the iliopubic eminence and inserted onto the lesser trochanter. Through finite element simulations, the hip was extended from 30° flexion to full extension, followed by either 30° internal or external rotations. Contact area, contact location, and contact-surface excursions were calculated at the pelvic and femoral interfaces and correlated to 28 anatomical measurements of the pelvis and femur. Iliopsoas-pelvic contact was localized to the iliopubic eminence, increasing during external rotation and decreasing during internal rotation. Femoral head contact was concentrated in the anterior 2–4 o’clock region; femoral-neck contact occurred in 38 hips (19%) at 30° internal rotation. Iliopsoas excursion along the iliopubic eminence was greater during extension (9.05 mm) than during internal or external rotations (2.91 and 3.19 mm, respectively) and was primarily in the superior-inferior direction, whereas rotation produced a larger mediolateral contribution. Contact excursions between the iliopsoas and femoral head were more consistent in magnitude across movements but differed in direction. Iliopubic excursion was primarily associated with lesser-trochanter position and femoral inclination. These findings characterize the population-level baseline iliopsoas contact mechanics for future studies of snapping, impingement, and associated treatments.

## 1. Introduction

The iliopsoas muscle, composed of the psoas major and iliacus, acts as the primary flexor of the hip (Andersson et al., 1995; Tatu et al., 2001). Originating from the lumbar spine and inner pelvis, these muscles converge to insert onto the lesser trochanter of the femur (Tatu et al., 2001). During dynamic motion, this musculotendinous unit follows a curved path over the iliopubic region and anterior proximal femur. In addition to generating hip-flexion force, the iliopsoas has been proposed to contribute to dynamic stabilization of the hip and lumbopelvic region (Andersson et al., 1995; Yoshio et al., 2002). Its mechanical interaction with the surrounding osseous surfaces is therefore relevant to both normal force transmission and iliopsoas-related pathology.

Iliopsoas disorders, like internal snapping hip syndrome and iliopsoas impingement, arise from interactions between the iliopsoas tendon and the underlying osseus structures (Anderson, 2016). Internal snapping is frequently described in young athletes and dancers and is attributed to dynamic translation of the iliopsoas over the iliopubic eminence or anterior femoral head (Lee et al., 2013; Wahl et al., 2004; Winston et al., 2007). Iliopsoas impingement has been associated with a characteristic anterior labral lesion near the 3 o’clock position (Blankenbaker et al., 2012; Domb et al., 2011; Heyworth et al., 2007). Unfortunately, direct measurement of iliopsoas-bone interactions during in vivo motions is difficult due to the deep location and complex morphology of the muscle and tendon (Audenaert et al., 2020; Guillin et al., 2009).

Cadaveric testing has shown that psoas tendon tension and bone–tendon interface pressure vary with hip flexion (Yoshio et al., 2002). Variation in femoral version and lesser-trochanteric morphology have previously been associated with the likelihood of iliopsoas-related symptoms and the response to treatments (Fabricant et al., 2012; Gómez-Hoyos et al., 2015; Schröder et al., 2015). However, the effects of variation in an individual’s bony anatomy on the contact mechanics between the iliopsoas and native bone, including contact area, location, sliding distance, remains unquantified.

Given the challenges of in vivo characterizations, finite element modeling offers a powerful tool to simulate iliopsoas mechanics. Finite element representations of the psoas and iliacus have demonstrated the importance of preserving complex muscle geometry when evaluating hip muscle mechanics (Blemker and Delp, 2005). Subsequent studies examined iliopsoas contact in implant-specific cadaveric models (Zumbrunn et al., 2018), predicted tendon wrapping and moment arms with a discrete-element approach (Audenaert et al., 2019), and simulated snapping in a statistical-shape virtual population (Audenaert et al., 2020). To our knowledge, prior studies have not combined a deformable three-dimensional musculotendinous representation with a large cohort of CT-based anatomies to quantify population level iliopsoas contact mechanics.

Accordingly, this study developed a semi-automated CT-based finite element workflow with subject-specific osseous geometry to characterize native peri-acetabular iliopsoas mechanics in 200 hips. The specific objectives were to: (1) quantify kinematic-dependent contact between the iliopsoas and the iliopubic eminence, femoral head, and femoral neck and (2) identify CT-derived anatomical features associated with contact area and excursion. We hypothesized that native contact would remain spatially constrained to the iliopubic eminence and anterior femoral head, whereas posture and proximal-femoral morphology would influence cumulative contact area and the direction of tendon sliding.

## 2. Methods

### 2.1 Study cohort and anatomical coordinate systems

This computational study analyzed a database comprising 100 reconstructed computed tomography (CT) scans (200 native hips without prior hip surgery or osteoporosis; 39% female/61% male; age, 72 ± 11 years; height, 170 ± 8 cm; weight, 66.7 ± 16.3 kg). CT slice thickness was 0.60 mm, and in-plane pixel spacing ranged from 0.39 to 0.98 mm (mean, 0.74 mm).

Anatomical coordinate systems were established for the pelvis and femur (Fig. 1a). The pelvic anterior-posterior (A/P) axis was normal to a plane formed by the anterior superior iliac spines and the mid-pubis point, with the positive direction oriented anteriorly. The femoral superior–inferior (S/I) axis connected the most distal point of the trochlear groove to the center of a sphere fitted to the femoral head. The medial–lateral (M/L) axis was aligned with the projection of the posterior condylar axis onto the plane perpendicular to the S/I axis. The origins of the pelvic and femoral coordinate systems were the centers of the acetabulum and femoral head, respectively.

**Fig. 1.**
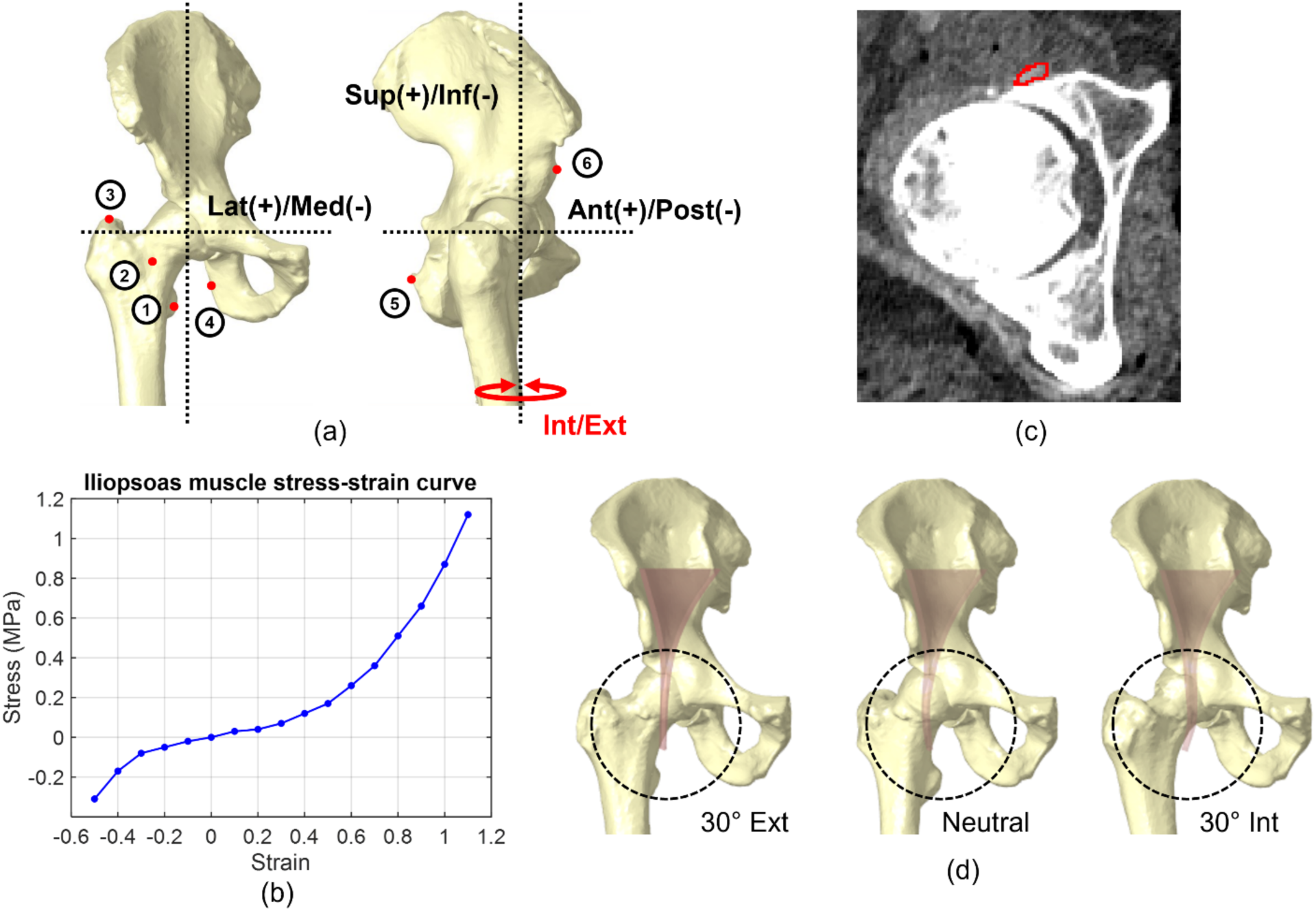
Overview of the subject-specific modeling and simulation framework. **(a)** Anatomical coordinate systems and landmarks used for morphological measurements. The labeled features are: (1) Femoral lesser trochanter; (2) Anterior and posterior intertrochanteric crests; (3) Femoral greater trochanter; (4) Widest point on the ischium; (5) Most posterior point of the ischial tuberosity and (6) AIIS**. (b)** Passive muscle nominal stress-strain data used as the muscle constituent of the regional effective musculotendinous material model. **(c)** Representative CT slice showing manual selection of the wrapped muscle cross-section at the iliopubic eminence. **(d)** Representative postures at the end of extension and at 30° of external and internal rotation. (Dashed circle highlights the primary region of muscle wrapping and contact around the hip joint.)

### 2.2 Subject-specific finite element model and simulated motion

A semi-automated pipeline integrated coordinate-system alignment, anatomical measurements, finite element model generation, simulation, and post-processing (Fig. 2a). Simulations were solved in Abaqus/Explicit (SIMULIA, Providence, RI, USA). The pelvis and femur were modeled as rigid bodies and meshed with 1-mm first-order tetrahedral elements. The lesser-trochanter insertion of the iliopsoas tendon was identified as the most medial prominence of the femur between 80% and 95% of femoral length. The iliacus origin was defined by two iliac surface endpoints within ±5 mm of ASIS height. These endpoints were identified from a transverse iliac contour using quadratic curve fitting and a deviation threshold of 2 mm. A short distal taper was removed before meshing to avoid poorly shaped elements. Because the CT field of view excluded the lumbar origin of psoas major, the model represents the peri-acetabular iliopsoas unit using iliacus-derived geometry rather than the complete subject-specific psoas major.

**Fig. 2.**
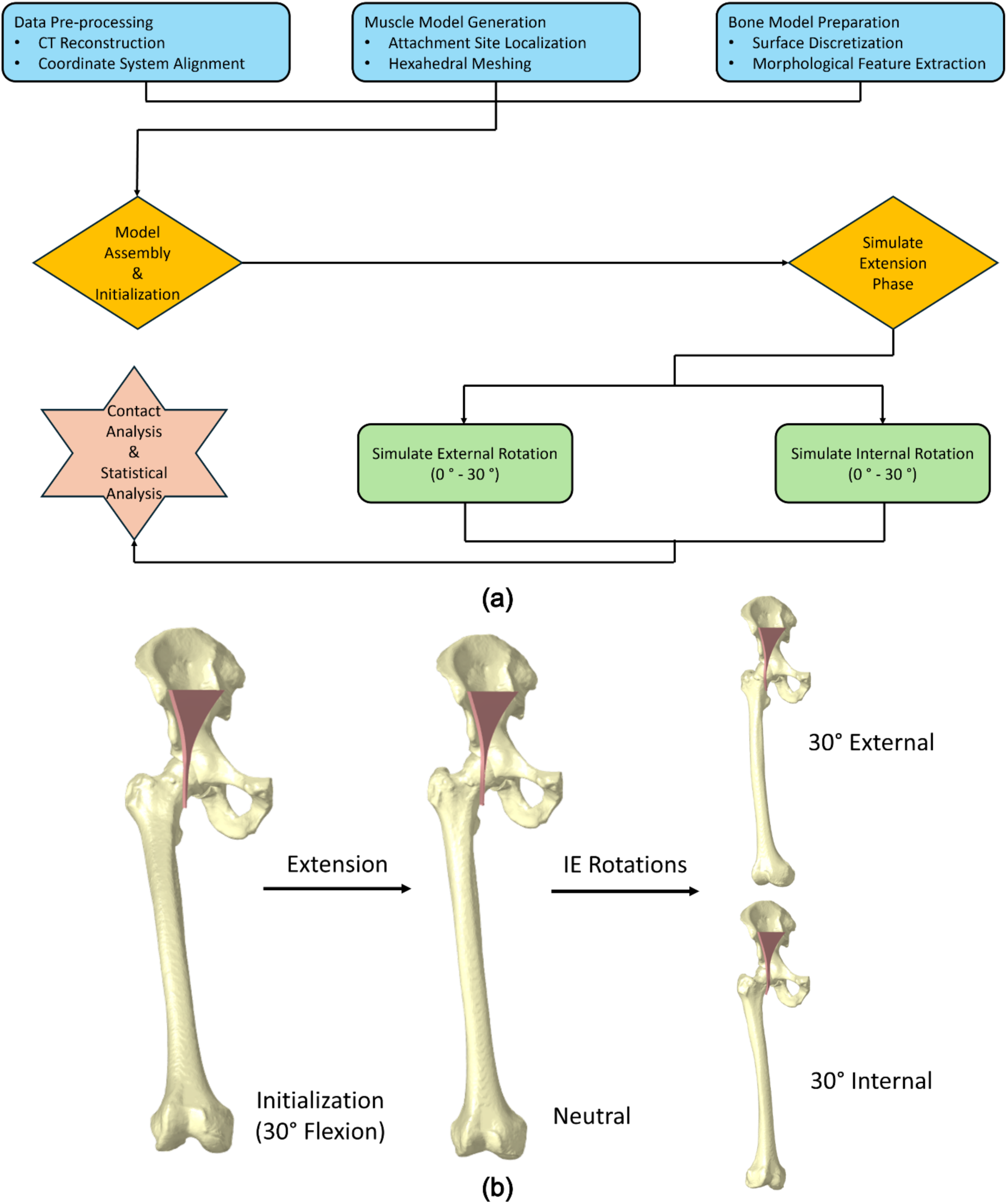
Subject-specific finite element workflow and simulated hip motions. (a) CT preprocessing, muscle and bone model preparation, model assembly, motion simulation, and contact and statistical analyses. (b) Representative model initialized at 30° flexion, extended to neutral, and then rotated separately to 30° external rotation or 30° internal rotation.

Local wrapping over the iliopubic eminence was determined by manually segmenting the cross-section of the psoas tendon from the CT scans at the height of the eminence (Fig. 1c). A structured musculotendinous volume connecting the origin, wrapping point, and insertion was meshed with 1-mm first-order reduced-integration hexahedral elements (C3D8R) with five elements through the thickness. Origin and insertion nodes were kinematically coupled to the pelvis and femur. A mesh convergence analysis showed less than 2% change in regional contact area by doubling the mesh resolution.

The iliopsoas was modeled as a continuous musculotendinous volume with separate material assignments for the proximal muscle region, distal tendon region, and transition bands. Spatially varying effective material properties were assigned using an iso-strain rule-of-mixtures formulation:

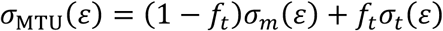

where *σ*_MTU_ is the effective nominal stress of the musculotendinous unit, *σ_m_* is the passive muscle nominal stress obtained from the uniaxial stress–strain data (Fig. 1b, Yang et al., 2025), *σ_t_* is the estimated tendon nominal stress, and *f_t_* is the local effective tendon fraction. Apparent tendon modulus was calculated from Zumbrunn et al. (2018):

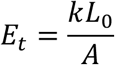

where k = 339.4 N/mm, *L*_0_= 56.5 mm, and A = 13.9 mm × 3.8 mm = 52.8 mm², yielding *E_t_* = 363 MPa. For tensile strain (ε > 0), tendon stress was approximated as

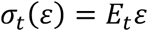

For ε ≤ 0, the tendon contribution was set to zero. The proximal muscle-dominant region used passive muscle properties (*f_t_* = 0). Transition bands’ weights were based on cadaveric circumferential muscle/tendon proportions at the labral (*f_t_* = 0.18), transcapsular (*f_t_* = 0.21), and lesser-trochanter levels (*f_t_* = 0.31) (Gómez-Hoyos et al., 2021). Regional nominal stress-strain data were entered using Abaqus HYPERELASTIC, TEST DATA INPUT with Poisson’s ratio 0.475.

The contact between the deformable musculotendinous model and rigid bones was considered frictionless and defined using a penalty contact mechanical constraint. The pelvis was fixed, and the femur rotated about the femoral-head center without translation. Each model was initialized at 30° flexion (treated as the stress-free reference state with no initial pretension), extended to neutral, and then branched from the neutral configuration into separate 0°–30° external-rotation (ER) and internal-rotation (IR) simulations (Fig. 1d & Fig. 2b). Each 30° phase was applied over 2.0 s using a smooth ramp, with output every 0.05 s (41 frames; approximately 0.75° per frame).

### 2.3 Contact area quantification and spatial localization

Regions with contact pressure greater than zero were considered to be in active contact. Instantaneous contact area was quantified separately on the iliopubic eminence, acetabular rim, femoral head, and femoral neck. Cumulative contact area was defined as the total surface area contacting during at least in one frame per phase. Femoral-head contact was mapped to a clock face in the standardized right-hip orientation, with 12 o’clock superior and 3 o’clock anterior. For each hip and frame, sector area was normalized by total femoral-head contact area. Frames without head contact were assigned to a “No Contact” category, and specimen-level percentages were averaged across the cohort.

### 2.4 Contact-surface excursion

Contact-surface excursion was quantified separately at pelvic and femoral interfaces. At each frame, active bone contact nodes were identified, and the nearest node on an adjacent musculotendinous surface layer was located in the deformed configuration. That muscle node’s relative displacement between consecutive frames was assigned to the corresponding bone node. Frame-wise total displacement and absolute M/L, A/P, and S/I components were accumulated within each phase. For each hip and motion phase, the bone node with the greatest total cumulative excursion was identified. The mediolateral, anteroposterior, and superoinferior cumulative excursions at that same node were then recorded as the directional components of peak excursion. This metric represents local musculotendinous surface travel through the contact region, not frictional tangential slip between fixed coincident material points.

### 2.5 Anatomical associations and statistical analysis

Twenty-eight previously calculated CT-derived anatomical variables were directly adopted from our previous study of the same 200 hips (Table 1; Han et al., 2026). Spearman correlations were used to explore their associations with phase-accumulated femoral-head contact area and direction-resolved peak excursion. Statistical analyses were performed using MATLAB (MathWorks, Natick, MA, USA), with the significance level set at 0.05.

**Table 1.** CT-derived anatomical feature set. The feature set comprised 14 anatomical features. Landmark-based features were represented by mediolateral (M/L), anteroposterior (A/P), and superoinferior (S/I) coordinates, yielding 28 anatomical variables in total.

| Category | Anatomical Features | Representation | No. of Variables |
|---|---|---|---|
| Acetabular descriptors | Acetabular version; Acetabular inclination; Acetabular depth | Scalar | 3 |
| Global femoral descriptors | Femoral version; Femoral inclination; Femoral head radius; Femoral neck diameter | Scalar | 4 |
| Femoral landmark positions | Anterior intertrochanteric crest; Posterior intertrochanteric crest; Lesser trochanter; Greater trochanter | Each represented by M/L, A/P, and S/I coordinates | 12 |
| Pelvic landmark positions | AIIS; Most posterior point of the ischial tuberosity; Widest point on the ischium | Each represented by M/L, A/P, and S/I coordinates | 9 |
| **Total** | **14 anatomical features** |  | **28** |

## 3. Results

### 3.1 Model completion and contact patterns

All 200 hips were processed and simulated without exclusion. Across specimens, the model reproduced a continuous wrapped path over the iliopubic eminence.

### 3.2 Posture-dependent contact area

Instantaneous contact area changed systematically from 30° flexion to neutral and during subsequent axial rotation (Fig. 3a). At neutral, mean femoral-head contact area was 28.81 mm² (95% CI, 26.18–30.70), whereas iliopubic-eminence contact was 87.81 mm² (79.24–95.11).

**Fig. 3.**
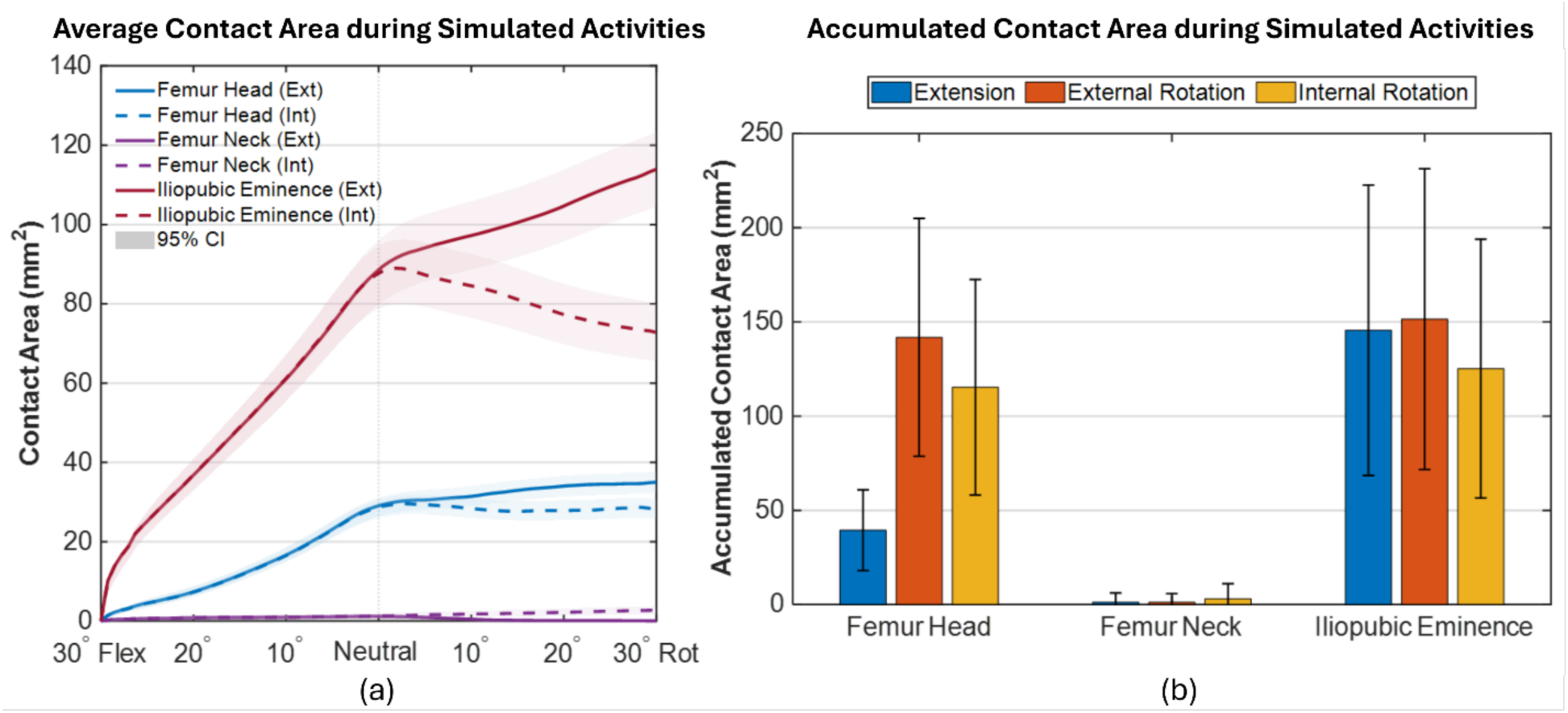
Posture-dependent and phase-accumulated contact area (n = 200 hips). **(a)** Mean instantaneous contact area on the iliopubic eminence, femoral head, and femoral neck during extension from 30° of flexion to neutral, followed by external or internal rotation to 30°. Solid and dashed lines denote the external- and internal-rotation branches, respectively; shaded bands denote 95% confidence intervals. 95% confidence intervals were calculated as the mean ± 1.96 standard errors. **(b)** Mean nonduplicated surface area that experienced contact at any frame within each phase; error bars denote one standard deviation.

During ER, both regions increased, reaching 35.01 mm² (32.40–37.63) on the femoral head and 113.94 mm² (104.58–123.30) on the iliopubic eminence at 30°. During IR, femoral-head contact remained near the neutral value at 28.12 mm² (25.66–30.57), while iliopubic contact decreased to 72.77 mm² (65.48–80.05) at 30°. Acetabular-rim contact occurred in 18 hips (9%) at any evaluated posture and was negligible at the cohort level. Femoral-neck contact was minimal during extension and ER but occurred in 38 hips (19%) at 30° IR. Including hips without neck contact, the cohort mean at this posture was 2.74 mm² (1.74–3.74).

Phase-accumulated contact footprints were larger than the corresponding instantaneous contact patches (Fig. 3b). Mean femoral-head accumulated area was 39.46 mm² during extension, 141.81 mm² during ER, and 115.32 mm² during IR. Corresponding iliopubic-eminence values were 145.60, 151.50, and 125.20 mm², respectively. Cohort-mean femoral-neck accumulated area remained below 5 mm² in all phases.

### 3.3 Spatial localization

Representative pressure maps showed that pelvic contact remained localized to the iliopubic eminence despite posture-dependent changes in magnitude (Fig. 4). Femoral contact was predominantly confined to the anterior head. Clock-face analysis demonstrated that the 3–4 o’clock sector contributed the largest proportion of femoral-head contact, with the 2–3 o’clock sector providing most of the remainder during both rotation branches (Fig. 5). Sector contributions changed gradually with rotation rather than shifting abruptly around the head. During IR, the proportion of hips without head contact increased and, in contact-positive hips, the patch occasionally extended distally from the anterior head onto the femoral neck.

**Fig. 4.**
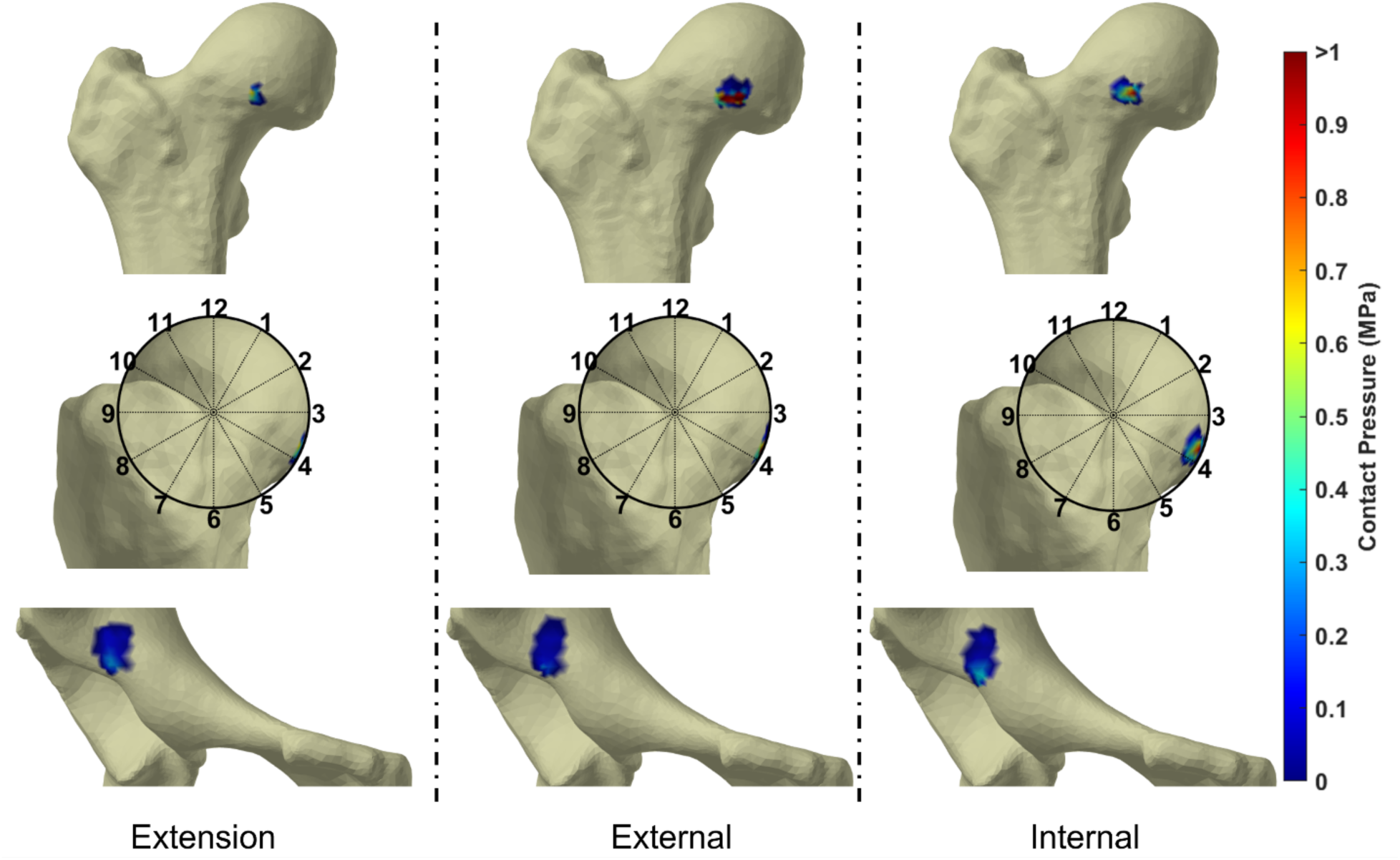
Representative contact pressure distributions between the iliacus and bony surfaces for three postures: the neutral endpoint of extension, 30° external rotation and 30° internal rotation. The top row shows contact on the proximal femur in anterior view; the middle row shows the femoral head with the clock-face partition used for spatial localization in lateral view; the bottom row shows pelvic contact localized to the iliopubic eminence.

**Fig. 5.**
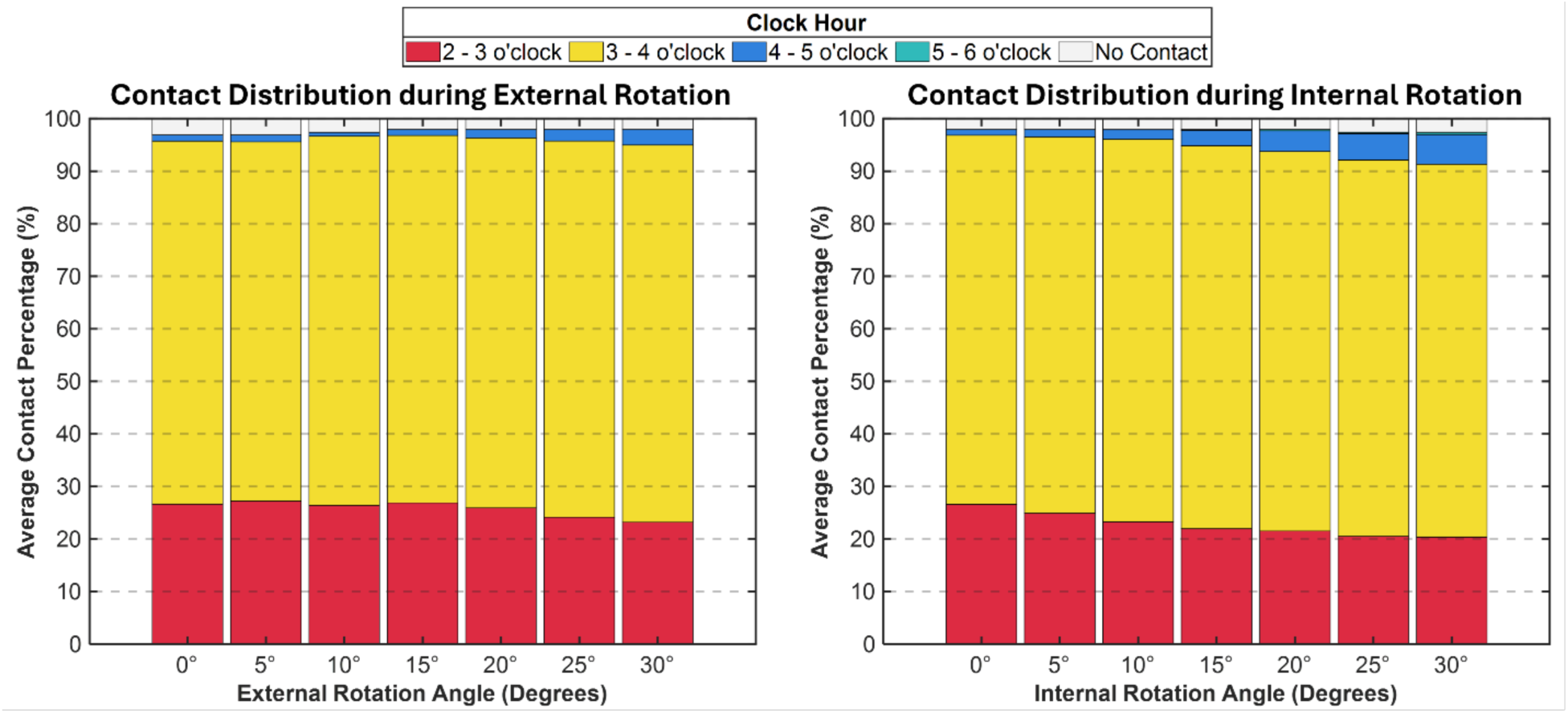
Population-averaged femoral-head contact localization across axial rotation. Stacked bars show the mean specimen-level percentage of contact area in the 2-3, 3-4, 4-5, and 5-6 o’clock sectors during external rotation **(left)** and internal rotation **(right)**.

### 3.4 Contact-surface excursion

Peak cumulative excursion at the iliopubic eminence was greatest during extension (9.05 ± 2.22 mm, mean ± SD), compared with ER (3.19 ± 1.26 mm) and IR (2.91 ± 1.17 mm) (Fig. 6a). Extension was dominated by S/I travel (8.49 ± 2.12 mm), whereas the rotational phases had a larger relative M/L contribution. On the femoral head, total excursion was more similar across phases, averaging 6.49 mm during extension, 5.00 mm during ER, and 5.38 mm during IR (Fig. 6b). M/L excursion increased from 1.60 ± 0.93 mm during extension to 4.63 ± 3.02 and 4.92 ±

**Fig. 6.**
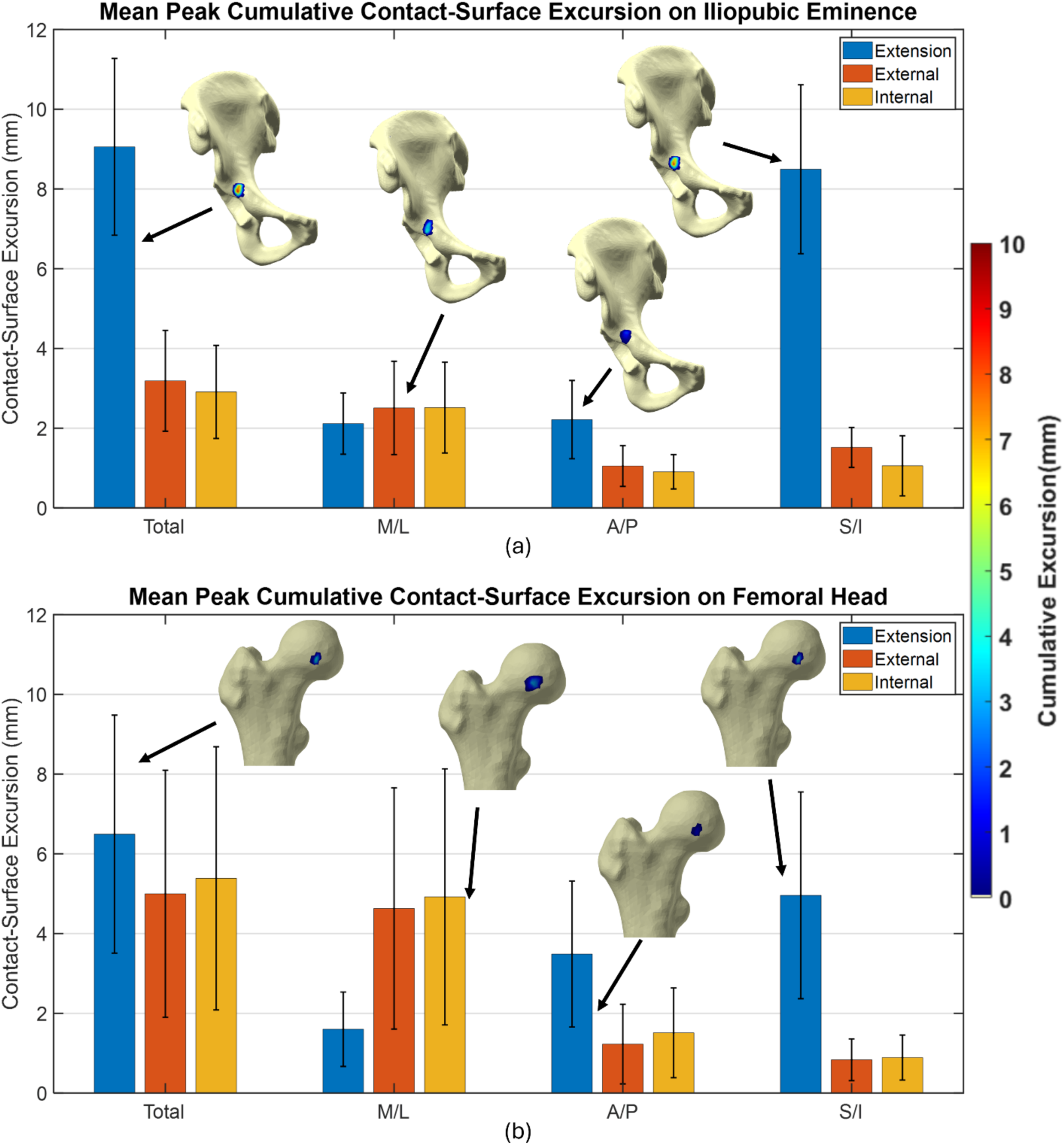
Mean peak cumulative contact-surface excursion on the iliopubic eminence **(a)** and femoral head **(b)** during extension, ER, and IR. Bars show total excursion and absolute ML, AP, and SI components; surface maps illustrate representative distributions. Error bars denote one standard deviation.

3.21 mm during ER and IR, respectively. Conversely, extension produced the largest A/P (3.49 ± 1.83 mm) and S/I (4.96 ± 2.59 mm) components.

### 3.5 Exploratory anatomical associations

Phase-accumulated femoral-head contact area showed modest associations with proximal-femoral size and landmark position (Fig. 7). During ER, accumulated area increased with femoral-head radius (*ρ* = 0.37, *p* < 0.001) and femoral-neck diameter (*ρ* = 0.37, *p* < 0.001). During IR, it increased with neck diameter (*ρ* = 0.39, *p* < 0.001) and decreased as the anterior intertrochanteric crest was positioned more anteriorly (*ρ* = −0.42, *p* < 0.001).

**Fig. 7.**
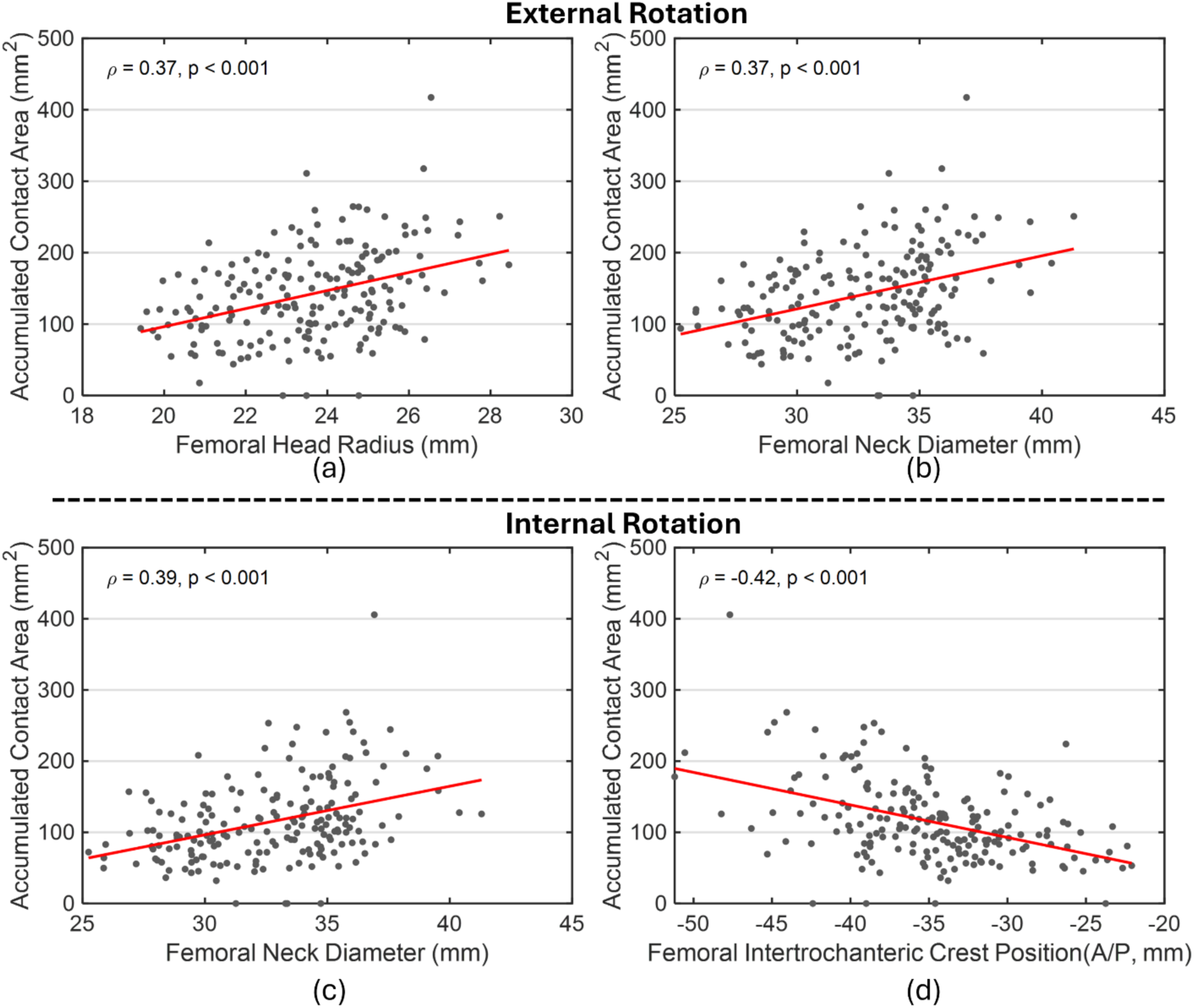
Selected correlation between phase-accumulated femoral-head contact area and proximal-femoral anatomy. Scatter plots show external-rotation associations with femoral-head radius **(a)** and femoral-neck diameter **(b)** and internal-rotation associations with femoral-neck diameter **(c)** and anterior intertrochanteric-crest A/P position **(d)**.

The strongest excursion associations involved iliopubic S/I excursion during ER (Fig. 8). Excursion increased with a more lateral anterior intertrochanteric crest (*ρ* = 0.63, *p* < 0.001) and lesser trochanter (*ρ* = 0.74, *p* < 0.001), and decreased as femoral inclination increased (*ρ* = −0.69, *p* < 0.001). Associations in the same directions were present during IR but were weaker (*ρ* = 0.38, 0.46, and −0.42, respectively).

**Fig. 8.**
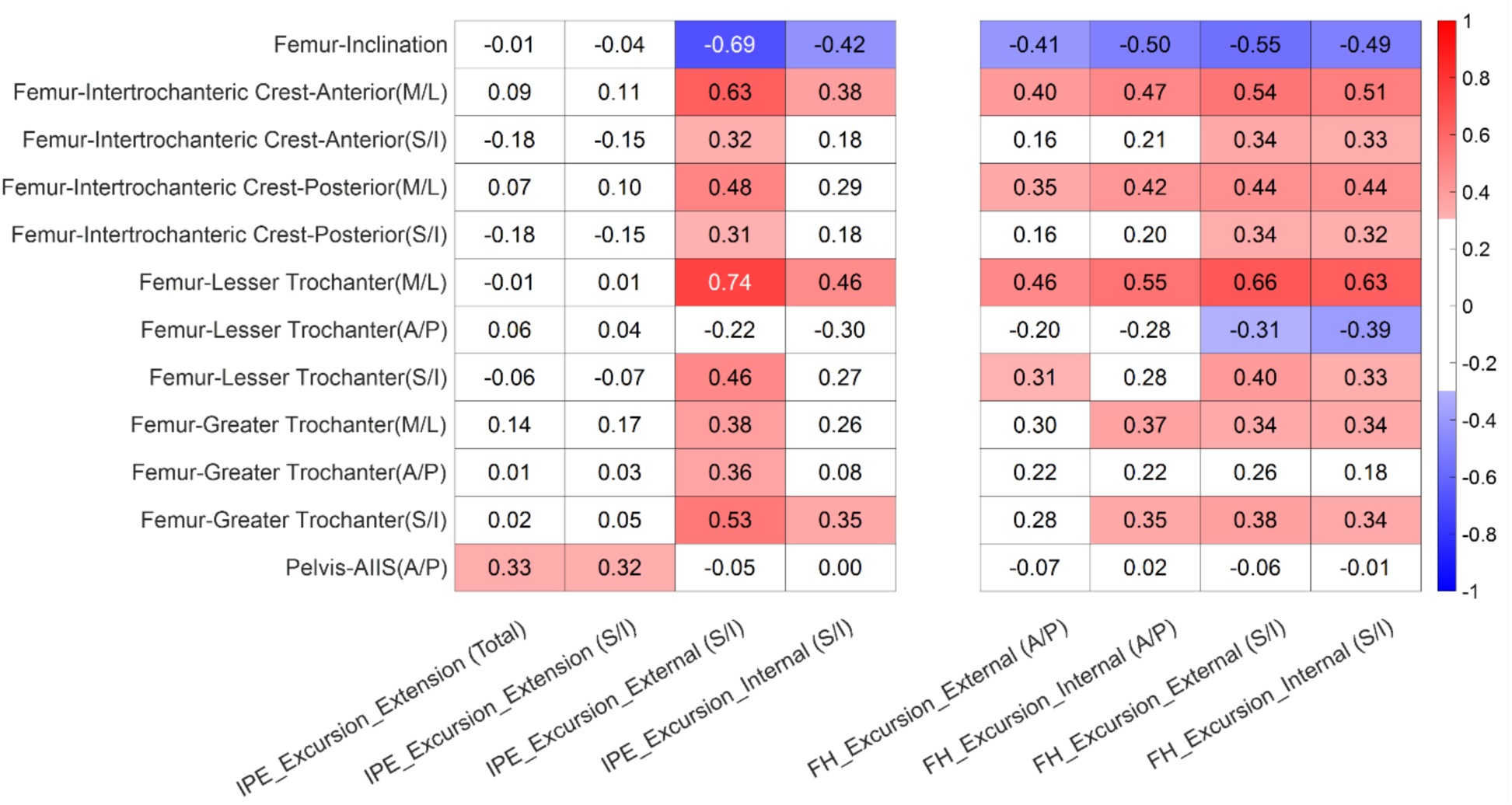
Anatomical variables with direction-resolved peak cumulative excursion. Heat maps show Spearman correlation coefficients for iliopubic eminence (IPE) excursion **(left)** and femoral head (FH) excursion **(right)** during extension, external and internal rotation.

## 4. Discussion

The present study used subject-specific CT-based finite element models of 200 hips to characterize native iliopsoas–bone interaction during extension and axial rotation. Five principal findings emerged in this study. First, the iliopubic eminence remained the dominant pelvic contact site, although contact magnitude changed with posture and diverged between external and internal rotation. Second, femoral contact was predominantly head-based and confined to the anterior 2–4 o’clock region and femoral-neck contact occurred only in a minority of hips during internal rotation. Third, instantaneous contact area and phase-accumulated footprint described different aspects of the interaction, because a relatively small patch traversed a broader surface during motion. Fourth, contact-surface excursion was interface- and direction-dependent: extension generated the greatest iliopubic excursion and was superoinferior-dominant, whereas axial rotation shifted travel toward the mediolateral direction. Finally, anatomical variables correlated more strongly with excursion than with contact area, which suggests that osseous morphology may influence the path of local tissue travel more than the location of the primary contact sites.

Internal snapping hip is commonly described as translation of the iliopsoas over the iliopubic region and anterior femoral head (Ilizaliturri et al., 2005; Tatu et al., 2001; Yen et al., 2015). Our models support the iliopubic eminence was the principal pelvic constraint. Contact remained localized to the same small region throughout extension and both rotation branches, despite changes in magnitude. Direct acetabular-rim contact occured in only 9% of hips and contributed little at the cohort level. This pattern is consistent with descriptions of the psoas valley and asymmetric anterior acetabular contour as a channel that guides the iliopsoas toward the hip (Kuroda et al., 2020; Vandenbussche et al., 2008). Cadaveric passive-kinetic testing has shown that psoas tendon tension and bone–tendon interface pressure vary with hip flexion, providing experimental context for the posture-dependent contact magnitude observed in the study (Yoshio et al., 2002). The increase in iliopubic contact during external rotation and decrease during internal rotation likely reflect changes in the direction of the distal musculotendinous path relative to a fixed pelvic constraint. Thus, the iliopubic eminence appears to act as a stable redirection point rather than a contact site that migrates substantially with posture.

On the femoral side, contact was concentrated on the anterior head, particularly within the 3–4 and adjacent 2–3 o’clock sectors. This location corresponds to the anterior “3 o’clock” labral lesions described in iliopsoas impingement (Blankenbaker et al., 2012; Domb et al., 2011) and to the close anatomic relationship between the iliopsoas and anterior capsulolabral complex (Alpert et al., 2009). However, the present models did not include the labrum or capsule and therefore cannot demonstrate labral impingement or injury. Instead, they establish that native wrapping creates a reproducible anterior mechanical corridor near this clinically implicated region. The head-dominant pattern is also compatible with the proposed stabilizing role of the iliopsoas at the femoral head (Hirase et al., 2020). Femoral-neck contact represented a secondary pathway: it was minimal during extension and external rotation and occurred in 19% of hips at 30° internal rotation. Its low cohort-average area suggests that neck engagement is not a defining feature of normal passive wrapping, although it may become relevant in selected hips or under loading conditions not represented in the current study.

Endpoint contact area alone did not capture the full spatial extent of the interaction. On the femoral head, the instantaneous contact patch remained small, whereas the nonduplicated area contacted over a rotation phase was several times larger (Fig. 3). The patch therefore swept across a broader anterior surface without leaving the same general clock-face region. At the iliopubic eminence, accumulated footprint was similar during extension and external rotation despite different endpoint contact areas, showing that the surface involved over a motion cannot be inferred from a single posture. This accumulated metric represents the union of contacted surface, not a time integral, loading dose, or contact duration. It nevertheless provides a useful spatial measure for future comparisons of native and surgically altered geometries.

The excursion results further show that a spatially stable footprint does not imply static local mechanics. At the iliopubic eminence, peak cumulative excursion during extension was approximately three times that during either rotation branch (Fig. 6). Extension was dominated by superoinferior travel, consistent with the musculotendinous unit translating along the pelvic constraint as the hip moved toward neutral. Axial rotation produced smaller total pelvic excursion but a greater relative mediolateral component as the distal attachment rotated about the femoral axis. At the femoral head, total excursion was more comparable across phases, but its directional composition changed: extension had larger anteroposterior and superoinferior components, whereas rotation was predominantly mediolateral. These interface-specific patterns distinguish movement along a relatively fixed pelvic pulley from redistribution across the anterior femoral surface. Because snapping is a dynamic wrapping phenomenon rather than a purely positional abnormality (Audenaert et al., 2020; Lee et al., 2013; Piechota et al., 2016), direction-resolved excursion may be useful in future comparisons of asymptomatic and symptomatic hips.

The anatomical analyses indicate that different features influence contact footprint and excursion. Accumulated femoral-head contact area showed modest positive associations with femoral-head radius and neck diameter (Fig. 7). These relationships may partly reflect geometric scaling because area was expressed in absolute units rather than normalized to head size. During internal rotation, a more anteriorly positioned anterior intertrochanteric crest was associated with a smaller accumulated head-contact footprint, suggesting that local proximal-femoral contour redirects the musculotendinous path. Stronger relationships were observed for iliopubic superoinferior excursion during external rotation: excursion increased with a more lateral lesser trochanter and anterior intertrochanteric crest and decreased with increasing femoral inclination (Fig. 8). These features alter the position and orientation of the distal insertion and surrounding proximal-femoral contour relative to the fixed iliopubic constraint. Their direction-specific associations suggest that anatomy primarily modifies how tissue traverses the contact region rather than whether the primary contacts occur. This interpretation is broadly consistent with clinical and imaging studies linking lesser-trochanteric and proximal-femoral morphology to iliopsoas-related symptoms and treatment response (Fabricant et al., 2012; Gómez-Hoyos et al., 2015; Schröder et al., 2015). Nevertheless, these univariable correlations were exploratory and should not be interpreted as independent or causal predictors.

From a computational perspective, this study extends implant-specific finite element analyses (Zumbrunn et al., 2018) and statistical-shape-based models (Audenaert et al., 2020) by combining a deformable three-dimensional musculotendinous representation with 200 individual CT anatomies. The spatially varying effective material formulation incorporated regional changes in muscle and tendon contribution, while the semi-automated workflow preserved subject-specific osseous geometry and quantified contact location, swept footprint, and direction-resolved excursion. This combination establishes a population-level native reference while retaining the anatomical heterogeneity needed for patient-specific comparisons. The framework could subsequently assess how implant prominence, altered cup position, bony reshaping, or tendon procedures modify the native pathway, provided that such applications are accompanied by experimental or clinical validation.

Several limitations should be considered. First, the CT field of view excluded the lumbar origin of psoas major. Therefore, the model represents the peri-acetabular iliopsoas using iliacus-derived geometry rather than the complete subject-specific muscle. Second, the regional material formulation was an effective passive representation based on published data and was not validated against specimen-specific mechanical responses. Active contraction, physiologic pretension, and the multiple iliopsoas tendon slips were not represented (Lin et al., 2022). Third, bones were rigid, contact was frictionless, and the capsule, labrum, cartilage, and surrounding soft tissues were omitted. Therefore, the findings describe muscle–bone wrapping rather than capsulolabral stress or injury. Fourth, the older, nonsymptomatic cohort limits generalization to younger symptomatic populations commonly described in the snapping-hip literature (Lee et al., 2013; Yen et al., 2015). Finally, prescribed concentric motions were limited to extension from 30° flexion and 30° axial rotation and did not reproduce translation or high-velocity snapping.

Consequently, these findings define baseline native contact behavior rather than directly simulating symptomatic snapping or iliopsoas impingement.

In summary, native peri-acetabular iliopsoas contact is spatially constrained but mechanically dynamic. The iliopubic eminence acts as the dominant pelvic redirection site, while the musculotendinous unit contacts and sweeps across a consistent region of the anterior femoral head. Extension and axial rotation generate distinct interface-specific excursion patterns, and proximal-femoral morphology is more strongly related to the direction of tissue travel than to contact area alone. These findings provide a more complete native mechanical baseline for evaluating symptomatic snapping, iliopsoas impingement, and implant-related changes in the iliopsoas pathway.

## Acknowledgements

The authors declare that they have no conflicts of interest.

## Notes

### Competing Interest Statement

The authors have declared no competing interest.

## References

Alpert, J. M., Kozanek, M., Li, G., Kelly, B. T., & Asnis, P. D. (2009). Cross-sectional analysis of the iliopsoas tendon and its relationship to the acetabular labrum: An anatomic study. The American Journal of Sports Medicine, 37(8), 1594–1598. 10.1177/0363546509332817.

Anderson, C. N. (2016). Iliopsoas: Pathology, diagnosis, and treatment. Clinics in Sports Medicine, 35(3), 419–433. 10.1016/j.csm.2016.02.009.

Andersson, E., Oddsson, L., Grundström, H., & Thorstensson, A. (1995). The role of the psoas and iliacus muscles for stability and movement of the lumbar spine, pelvis and hip. Scandinavian Journal of Medicine & Science in Sports, 5(1), 10–16. 10.1111/j.1600-0838.1995.tb00004.x.

Audenaert, E. A., Khanduja, V., Bauwens, C., Van Hoof, T., Pattyn, C., & Steenackers, G. (2019). A discrete element model to predict anatomy of the psoas muscle and path of the tendon: Design implications for total hip arthroplasty. Clinical Biomechanics, 70, 186–191. 10.1016/j.clinbiomech.2019.09.004.

Audenaert, E. A., Khanduja, V., Claes, P., Malviya, A., & Steenackers, G. (2020). Mechanics of psoas tendon snapping: A virtual population study. Frontiers in Bioengineering and Biotechnology, 8, Article 264. 10.3389/fbioe.2020.00264.

Blankenbaker, D. G., Tuite, M. J., Keene, J. S., & Munoz del Rio, A. (2012). Labral injuries due to iliopsoas impingement: Can they be diagnosed on MR arthrography? AJR. American Journal of Roentgenology, 199(4), 894–900. 10.2214/AJR.11.8211.

Blemker, S. S., & Delp, S. L. (2005). Three-dimensional representation of complex muscle architectures and geometries. Annals of Biomedical Engineering, 33(5), 661–673. 10.1007/s10439-005-1433-7.

Domb, B. G., Shindle, M. K., McArthur, B., Voos, J. E., Magennis, E. M., & Kelly, B. T. (2011). Iliopsoas impingement: A newly identified cause of labral pathology in the hip. HSS Journal, 7(2), 145–150. 10.1007/s11420-011-9198-z.

Fabricant, P. D., Bedi, A., De La Torre, K., & Kelly, B. T. (2012). Clinical outcomes after arthroscopic psoas lengthening: The effect of femoral version. Arthroscopy, 28(7), 965– 971. 10.1016/j.arthro.2011.11.028.

Gómez-Hoyos, J., Schröder, R., Reddy, M., Palmer, I. J., Khoury, A., & Martin, H. D. (2015). Is there a relationship between psoas impingement and increased trochanteric retroversion?. Journal of Hip Preservation Surgery, 2(2), 164–169. 10.1093/jhps/hnv024.

Gómez-Hoyos, J., Márquez, W. H., Gallo, J. A., Khoury, A., Bernal-Sierra, S., & Martin, H. D. (2021). Iliopsoas muscle/tendon proportions at three levels of described arthroscopic tenotomy: An anatomic study in fresh cadaveric specimens. *Arthroscopy*, Sports Medicine, and Rehabilitation, 3(2), e297–e303. 10.1016/j.asmr.2020.09.017.

Guillin, R., Cardinal, E., & Bureau, N. J. (2009). Sonographic anatomy and dynamic study of the normal iliopsoas musculotendinous junction. European Radiology, 19(4), 995–1001. 10.1007/s00330-008-1212-6.

Han, X., Driesman, A. S., Myers, C. A., & Clary, C. W. (2026). Influence of Pelvic Tilt and Bone Morphology on Extra-Articular Bony Impingement in Total Hip Arthroplasty. Journal of Orthopaedic Research®, 44(7), e70249. 10.1002/jor.70249.

Heyworth, B. E., Shindle, M. K., Voos, J. E., Rudzki, J. R., & Kelly, B. T. (2007). Radiologic and intraoperative findings in revision hip arthroscopy. Arthroscopy: The Journal of Arthroscopic & Related Surgery, 23(12), 1295–1302. 10.1016/j.arthro.2007.09.015.

Hirase, T., Mallett, J., Barter, L. E., Dong, D., McCulloch, P. C., & Harris, J. D. (2020). Is the iliopsoas a femoral head stabilizer? A systematic review. *Arthroscopy*, Sports Medicine, and Rehabilitation, 2(6), e847–e853. 10.1016/j.asmr.2020.06.006.

Ilizaliturri, V. M., Jr., Villalobos, F. E., Jr., Chaidez, P. A., Valero, F. S., & Aguilera, J. M. (2005). Internal snapping hip syndrome: Treatment by endoscopic release of the iliopsoas tendon. Arthroscopy, 21(11), 1375–1380. 10.1016/j.arthro.2005.08.021.

Kuroda, Y., Rai, A., Saito, M., & Khanduja, V. (2020). Anatomical variation of the psoas valley: A scoping review. BMC Musculoskeletal Disorders, 21(1), Article 219. 10.1186/s12891-020-03241-1.

Lee, K. S., Rosas, H. G., & Phancao, J.-P. (2013). Snapping hip: Imaging and treatment. Seminars in Musculoskeletal Radiology, 17(3), 286–294. 10.1055/s-0033-1348095.

Lin, B., Bartlett, J., Lloyd, T. D., Challoumas, D., Brassett, C., & Khanduja, V. (2022). Multiple iliopsoas tendons: A cadaveric study and treatment implications for internal snapping hip syndrome. Archives of Orthopaedic and Trauma Surgery, 142(6), 1147–1154. 10.1007/s00402-021-04009-5.

Piechota, M., Maczuch, J., Skupiński, J., Kukawska-Sysio, K., & Wawrzynek, W. (2016). Internal snapping hip syndrome in dynamic ultrasonography. Journal of Ultrasonography, 16(66), 296–303. 10.15557/JoU.2016.0030.

Schröder, R. G., Reddy, M., Hatem, M. A., Gómez-Hoyos, J., Toye, L., Khoury, A., & Martin, H. D. (2015). A MRI study of the lesser trochanteric version and its relationship to proximal femoral osseous anatomy. Journal of Hip Preservation Surgery, 2(4), 410–416. 10.1093/jhps/hnv067.

Tatu, L., Parratte, B., Vuillier, F., Diop, M., & Monnier, G. (2001). Descriptive anatomy of the femoral portion of the iliopsoas muscle: Anatomical basis of anterior snapping of the hip. Surgical and Radiologic Anatomy, 23(6), 371–374. 10.1007/s00276-001-0371-9.

Vandenbussche, E., Saffarini, M., Taillieu, F., & Mutschler, C. (2008). The asymmetric profile of the acetabulum. Clinical Orthopaedics and Related Research, 466(2), 417–423. 10.1007/s11999-007-0062-x.

Wahl, C. J., Warren, R. F., Adler, R. S., Hannafin, J. A., & Hansen, B. (2004). Internal coxa saltans (snapping hip) as a result of overtraining: A report of 3 cases in professional athletes with a review of causes and the role of ultrasound in early diagnosis and management. The American Journal of Sports Medicine, 32(5), 1302–1309. 10.1177/03363546503258777.

Winston, P., Awan, R., Cassidy, J. D., & Bleakney, R. K. (2007). Clinical examination and ultrasound of self-reported snapping hip syndrome in elite ballet dancers. The American Journal of Sports Medicine, 35(1), 118–126. 10.1177/0363546506293703.

Yang, H., Colone, K., Haas, B., Myers, C. A., Rullkoetter, P. J., & Clary, C. W. (2025). Hip stability after total hip arthroplasty: Quantifying capsule and passive muscle contributions. Journal of Orthopaedic Research, 43(10), 1826–1839. 10.1002/jor.70030.

Yen, Y.-M., Lewis, C. L., & Kim, Y.-J. (2015). Understanding and treating the snapping hip. Sports Medicine and Arthroscopy Review, 23(4), 194–199. 10.1097/JSA.0000000000000095.

Yoshio, M., Murakami, G., Sato, T., Sato, S., & Noriyasu, S. (2002). The function of the psoas major muscle: Passive kinetics and morphological studies using donated cadavers. Journal of Orthopaedic Science, 7(2), 199–207. 10.1007/s007760200034.

Zumbrunn, T., Patel, R., Duffy, M. P., Rubash, H. E., Malchau, H., Freiberg, A. A., Muratoglu, O. K., & Varadarajan, K. M. (2018). Cadaver-specific models for finite-element analysis of iliopsoas impingement in dual-mobility hip implants. The Journal of Arthroplasty, 33(11), 3574–3580. 10.1016/j.arth.2018.06.029.

